# Understanding to what extent machine learning models for motor imagery decoding base their predictions on trustworthy neurophysiological markers

**DOI:** 10.64898/2026.12.08.770144

**Authors:** Bruno J. Zorzet, Victoria Peterson, Diego H. Milone, Rodrigo Echeveste

## Abstract

**Objective:** To quantify the extent to which machine learning decoders for motor imagery (MI) brain-computer interfaces (BCIs) rely on canonical sensorimotor rhythms, namely *α* (8–13 Hz) and *β* (13–30 Hz), and on activity over the sensorimotor cortex, instead of non-sensorimotor signal components that may undermine their utility in neurorehabilitation.

**Approach:** We evaluated four deep learning architectures (EEGNet, CTNet, ATCNet, and SincNet) alongside two classical common spatial pattern pipelines for within-subject left- versus right-hand MI decoding across three public electroencephalography (EEG) datasets (166 participants) differing in cue modality, cue persistence, and feedback. To disentangle feature reliance from intrinsic decoding capacity, we ablated or isolated *α* + *β* bands (8– 30 Hz) and five central sensorimotor electrodes at test time in unconstrained models. Models were retrained on these isolated bands and electrodes.

**Main results:** Reliance on *α* + *β* rhythms depended primarily on the dataset rather than on the model class. In the cohort with word cues and no feedback, removing *α* + *β* had minimal impact on nearly all models, whereas restricting inputs to *α*+*β* caused severe performance drops that persisted after retraining, indicating heavy reliance on out-of-band signals. In contrast, in both cohorts using arrow cues, both manipulations reduced accuracy across most models, with deep networks losing more under *α* +*β* isolation than ablation, showing that they combine sensorimotor rhythms with complementary out-of-band information. Spatially, restricting inputs to the five central electrodes lowered the accuracy of every model at test time, yet deep networks retrained on these electrodes largely recovered their baseline performance.

**Significance:** High accuracy does not guarantee that motor imagery decoders rely on sensorimotor rhythms, as experimental protocols may introduce shortcuts that models exploit. It is hence critical for decoders intended for neurorehabilitation to be audited in terms of the features they rely upon, and for experimental protocols to be designed to avoid spurious correlations.

## 1 Introduction

Brain-Computer Interfaces (BCIs) establish direct communication between the brain and external devices, translating neural activity into commands [1]. Among the different non-invasive neuroimaging recording techniques, surface electroencephalography (EEG) remains the most widely used technique due to its high temporal resolution, portability, and cost-effectiveness [2]. Within EEG-based BCIs, one of the most common paradigms is Motor Imagery (MI): the mental simulation of movements without motor execution [3]. By requiring users to internally modulate their cortical rhythms, MI-BCIs can be used as an assistive technology for functional restoration when motor pathways are damaged [4].

A key application of MI-BCIs is post-stroke neurorehabilitation, where feedback related to the motor mental intention promotes neuroplasticity to rebuild damaged corticospinal pathways [5, 6]. This therapeutic mechanism relies on shared neural substrates between motor execution and motor imagery [7, 8]. Neuroimaging studies using functional magnetic resonance imaging (fMRI) [9, 10], positron emission tomography (PET) [8], regional cerebral blood flow (rCBF) measurements [11], and transcranial magnetic stimulation (TMS) [12] confirm that MI activates the primary and supplementary motor areas. Neurophysiologically, this mental activation modulates Sensorimotor Rhythms (SMR) over the sensorimotor cortex, specifically within the *α* (8–13 Hz) and *β* (13–30 Hz) frequency bands [13, 14]. Furthermore, MI induces spatially localized event-related desynchronization (ERD), followed by event-related synchronization (ERS) during resting or rebound phases [15, 16].

To decode complex EEG signals into commands, traditional BCI pipelines rely on spatial filtering and linear classification. Common Spatial Patterns (CSP) [17] and its multi-band extension, Filter Bank CSP (FBCSP) [18], have served as gold-standard benchmarks in MI decoding [19]. One of the key strengths of CSP-based methods is their high model interpretability. CSP is a linear demixing model, where the estimated spatial patterns constitute the columns of a mixing matrix. Each spatial pattern can be related to neurophysiologically plausible brain activations. In the case of MI, such patterns may resemble the expected maximal energy changes over sensorimotor electrode sites across the relevant *α* and *β* frequency bands [19, 20]. This alignment between data-driven optimization and SMR neurophysiology has established the baseline for classical MI-BCI design.

With the advances in Deep Learning (DL), the field has increasingly transitioned toward more complex models to decode EEG signals on an end-to-end basis, by using convolutional neural networks (e.g., EEGNet [21]), long short-term memory architectures, attention mechanisms (e.g., ATCNet [22]), and transformers (e.g., CTNet [23]). DL models have shown competitive results, including generalization across datasets, subjects and sessions [24, 25], and they have also shown promise in boosting the performance of BCI systems in subjects where classical methods struggle to decode MI from weaker modulation [26]. However, the large number of free parameters of these models and the black-box nature of their behavior raise concerns regarding whether decisions are being driven by physiologically relevant features of the signal. High-complexity models are vulnerable to shortcut learning [27], that is, decoding relying on features that are not genuinely related to the task. In other words, models may be more prone to base their decisions on artifacts or confounders, as shown in medical AI applications [27, 28]. In the context of MI-BCI, possible shortcuts could include other synchronized physiological signals, such as visual cue-onset transients, ocular movements, or high-frequency muscular noise [29].

To address these black-box concerns, modern EEG-DL studies frequently deploy post-hoc Explainable AI (XAI) techniques, such as visualizing temporal/spatial convolutional filter weights [21], generating saliency maps, or applying feature attribution methods like DeepLIFT [30, 31]. However, these techniques were not designed to detect shortcut learning, and visual inspection alone cannot gauge to what extent a network actually depends on neurophysiological features. In this same direction, finding that a spatial kernel within a convolutional deep architecture resembles motor cortex brain activation does not guarantee that the model bases its predictions on the well-known SMR neuromarkers. Instead, one way to probe this dependence is through ablation or occlusion studies, in which different components of the signal are removed in order to estimate their contribution to performance [32].

In this work we identified, through extensive data experiments and simulations, putative decision drivers in deep learning models for within-subject binary MI-BCI classification. Concretely, this paper introduces a two-dimensional analysis designed to systematically evaluate whether DL architectures as well as classical ML models rely on canonical SMR neurophysiology or on broader spectral and spatial information beyond the sensorimotor cortex. We evaluated four representative deep learning architectures, contrasted against two classical CSP-based baselines, across three datasets (Cho2017 [33], Dreyer2023A [34], and Lee2019 [35]), comprising a total of 166 subjects, yielding six machine learning methods. To study which physiological properties drove the decisions within these models, both the spatial (role of the sensorimotor cortex) and spectral (role of *α* +*β* bands) domains were evaluated. To this end, two techniques for bias discovery in DL were used. On the one hand, isolation and ablation were applied at test time only (TO). On the other hand, isolation was applied during both training and testing (TT). We discuss how the construction of experimental paradigms may play an important role in the presence or absence of spurious correlations that may bias what models learn, and argue that it is critical to carefully consider how instructions are delivered, when and how to indicate the movement the subject should imagine, and whether and how to include feedback.

Understanding to what extent these models actually base their predictions on the expected neurophysiological markers is particularly significant when considering MI-BCIs as promising technologies for neurorehabilitation. Auditing these systems beyond model decoding capability opens the door to new avenues of research, where the delivery of accurate feedback based on genuine sensorimotor MI-related neuromarkers can promote MI ability learning, which ultimately could better potentiate the functional reorganization of the damaged brain [5, 6]. In addition, finding a relationship between model decoding capability and data acquisition protocols highlights the relevance of dedicating efforts to proper MI-BCI protocol design to mitigate shortcut learning.

## 2 Methods

To study neurophysiological putative model decoding, two dimensions of analysis were considered. In the spectral domain, we studied the sensitivity of decoding to the *α* +*β*, and in the spatial domain, the impact of sensorimotor electrodes on model performance. The spectral and spatial domain analyses were performed under two experimental schemes. In both schemes, the EEG signals were filtered by either keeping or removing the *α* + *β* bands, and by either keeping or removing signals from electrodes covering the sensorimotor cortex. The schemes differ in whether ablation and isolation were conducted at TO or TT. In the TO scheme, models were trained on a minimally preprocessed EEG signal, comprising the full spectrum (1 to 40 Hz) and a subset of channels, called the baseline montage, which includes the frontocentral (FC), central (C), and centroparietal (CP) electrodes. Then, during model testing, either frequency band or electrodes of interest were ablated or isolated from the EEG signals. These interventions reveal the impact of such information during inference for each of the models under analysis. In the TT scheme, signals were isolated both during training and testing, to evaluate the performance that models which were trained from scratch on the isolated signal can reach. With this, we evaluate to what extent a model is able to decode MI under these neurophysiological constraints. Each experiment was repeated across three datasets that differ in their acquisition protocols, and results were analyzed in a subject subpopulation defined by participants with decoding performance significantly better than chance with a baseline CSP-based model.

To perform the above-mentioned experiments, and investigate which aspects of the input signal drive decisions in MI-BCI decoding algorithms, we established a standardized workflow from raw data input to performance evaluation (Figure 1). It comprises raw data input (step 1), preprocessing (step 2), channel selection (step 3), model training (step 4), and the spectral and spatial isolation and ablation experiments (step 5). Each step is detailed in the following subsections.

**Figure 1:**
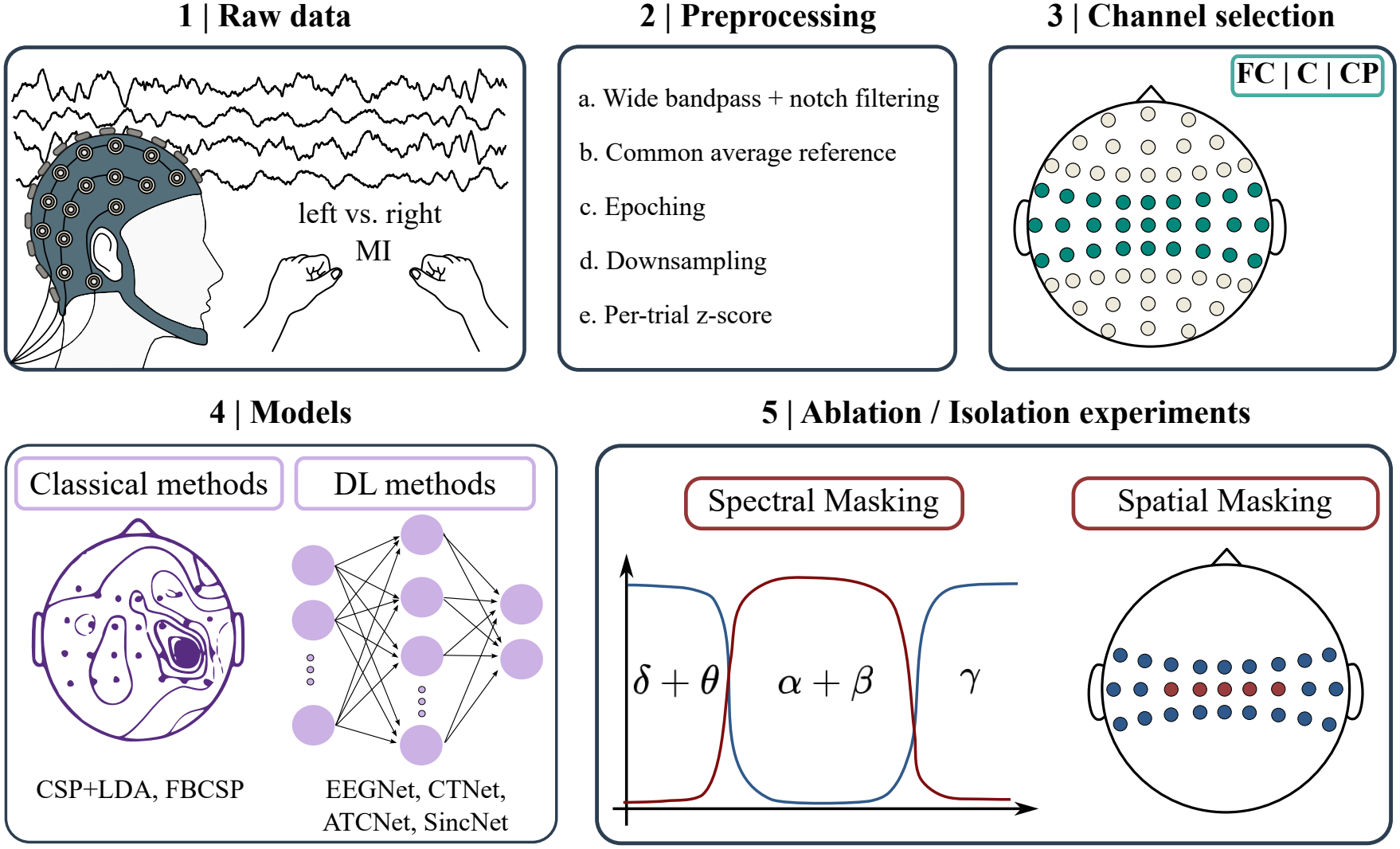
Overview of the experimental workflow for auditing spectral and spatial feature reliance in motor imagery (MI) decoding. (1) Starting from raw electroencephalography (EEG) recordings of left- versus right-hand MI across three public cohorts (Cho2017, Dreyer2023A, and Lee2019), (2) the signals undergo a standardized preprocessing pipeline comprising bandpass and notch filtering, common average referencing (CAR), trial epoching, downsampling, and per-trial *z*-score normalization. (3) Next, channels spanning the sensorimotor area, along the frontocentral (FC), central (C), and centroparietal (CP) lines, are selected to train (4) six decoding models covering two methodological paradigms: classical spatial-filtering baselines, namely Common Spatial Patterns with Linear Discriminant Analysis (CSP+LDA) and Filter Bank CSP (FBCSP), and end-to-end deep learning (DL) architectures, including purely convolutional networks (EEGNet, SincNet) and attention-based convolutional-transformer hybrids (CTNet, ATCNet). (5) Finally, model behavior is audited across spectral and spatial dimensions by contrasting sensorimotor rhythms (*α*+*β*) against out-of-band frequencies (*δ* + *θ* + *γ*), and core sensorimotor electrodes (C3, C1, Cz, C2, C4) against surrounding FC/C/CP channels. Feature reliance is evaluated via post-hoc isolation and ablation at test time only (TO) on unconstrained models, whereas intrinsic decoding capacity is assessed by retraining and testing models under isolated inputs (TT).

### 2.1 Datasets and Their Associated Experimental Protocols

Three publicly available motor imagery BCI (MI-BCI) datasets were utilized, all of which involve binary classification tasks evaluating the mental imagination of left- versus right-hand movements. These datasets were selected based on their large number of participants and experimental MI trials. Furthermore, given that the experimental protocol itself may influence the information available for the decoder to use, we selected one database comprising online feedback runs and two with no online feedback whatsoever. To ensure consistent comparison across cohorts, all trial timelines are aligned to visual cue onset (*t* = 0 s), and a uniform 2 s analysis epoch (*t* = 0.5 s to 2.5 s), highlighted in yellow in Figure 2, was extracted from every trial for decoding. In what follows, we describe each database and its corresponding experimental protocol in detail, as protocol differences may underlie the variability later observed in model decoding across datasets.

**Figure 2:**
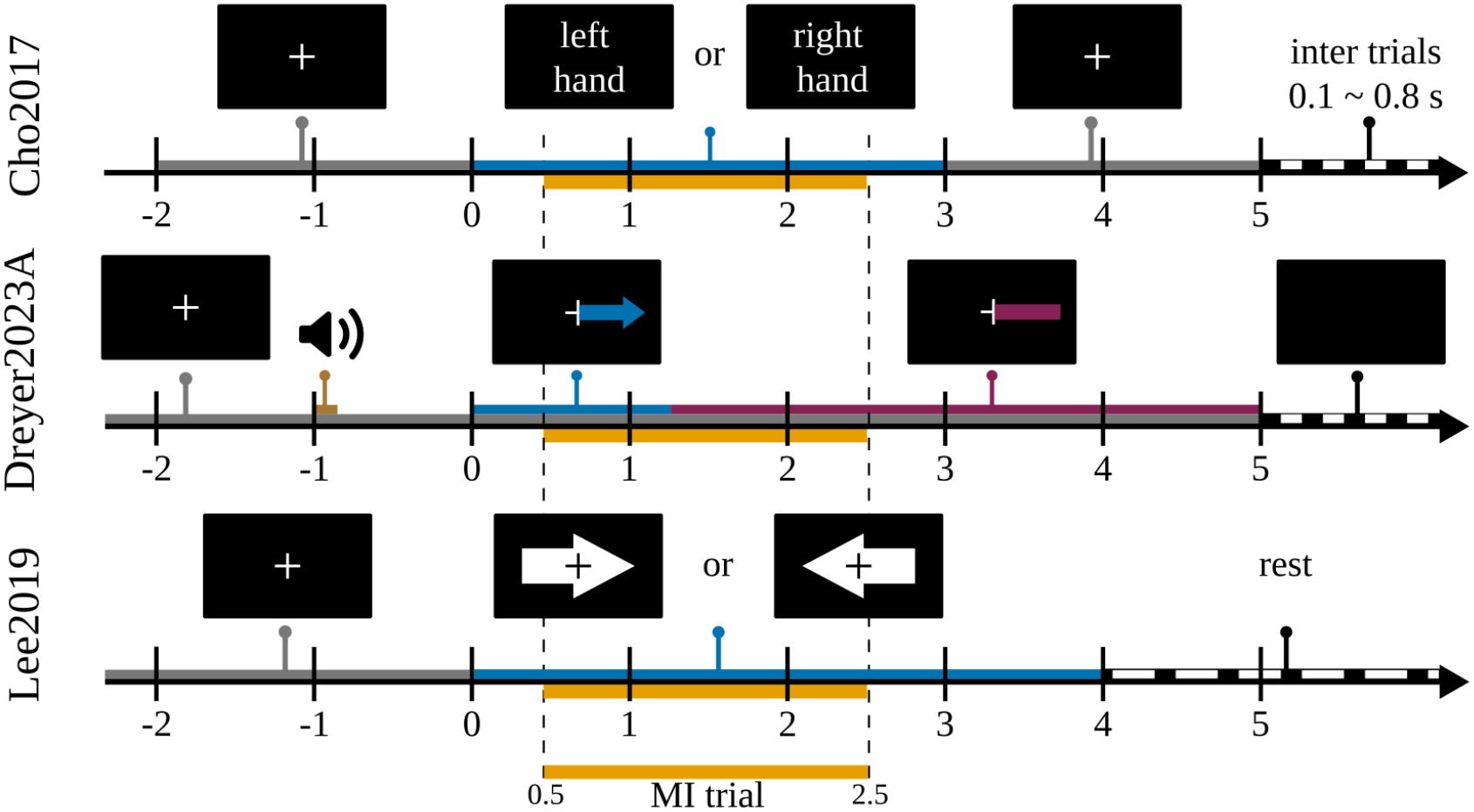
Experimental trial timelines for the three motor imagery (MI) datasets Cho2017 (top), Dreyer2023A (middle), and Lee2019 (bottom) aligned to visual cue onset (*t* = 0 s). Across all protocols, trials begin with a pre-cue baseline period (grey segments; only its last 2 s are shown) during which participants gaze at a central fixation cross on a black screen, with Dreyer2023A additionally presenting an acoustic warning tone (speaker icon) at *t* = *−*1 s. Following cue onset at *t* = 0 s, the active task structure diverges across cohorts in cue modality, cue persistence, and feedback availability. In Cho2017, a text instruction (“left hand” or “right hand”) is displayed for 3 s (*t* = 0 s to 3 s, blue segment) without feedback, followed by a 2 s post-cue fixation cross (*t* = 3 s to 5 s, grey segment) and a jittered inter-trial interval of 0.1–0.8 s (dashed segment). In Dreyer2023A, a directional arrow cues the target hand for 1.25 s (*t* = 0 s to 1.25 s, blue segment), transitioning into a sustained imagery period (*t* = 1.25 s to 5 s, purple segment) that displays a dynamic horizontal bar providing real-time classifier feedback (during feedback runs) before clearing to a blank black inter-trial screen at *t >* 5 s (dashed segment). In Lee2019, a large directional white arrow overlaid on the fixation cross remains visible for 4 s (*t* = 0 s to 4 s, blue segment) during open-loop MI without feedback, followed by a rest period at *t >* 4 s (dashed segment). The yellow bar bounded by vertical dashed lines (*t* = 0.5 s to 2.5 s, labeled “MI trial”) indicates the uniform 2 s decoding epoch extracted from every trial across all three datasets, illustrating how a fixed analysis window encompasses distinct combinations of persistent visual cues and online feedback depending on the experimental protocol.

#### Cho2017

The first dataset, originally reported in [33], comprises EEG recordings from 52 healthy participants (mean age 24.8 ± 3.86 years, 19 females). Scalp potentials were recorded at a sampling rate of 512 Hz using 64 Ag/AgCl active electrodes arranged according to the international 10-5 system. Each participant completed five or six experimental runs, with each run containing 20 trials per movement class. No feedback was provided to the participants in this dataset. Aligned to cue onset (*t* = 0 s), the trial protocol proceeded as follows (see Figure 2, top row):

- Pre-Cue Fixation (*t* = *−*2 s to 0 s): A black screen displaying a central fixation cross was presented for 2 s.
- Cue / Imagery Phase (*t* = 0 s to 3 s): Visual text instructions (“left hand”or “right hand”) appeared on screen for 3 s, defining the active motor imagery period.
- Post-Cue Fixation and Inter-Trial Rest (*t >* 3 s): At *t* = 3 s, the fixation cross reappeared for 2 s (*t* = 3 s to 5 s), followed by a variable inter-trial interval lasting between 0.1 and 0.8 s to prevent anticipatory artifacts.

#### Dreyer2023A

The second dataset is Dataset A of [34] and consists of 60 healthy participants (average age 29 ± 9.32 years, 29 females). Continuous EEG data were captured at 512 Hz using 27 active electrodes mapped to the international 10-20 system, with the reference at the left earlobe. The dataset followed the standard Graz training protocol [36] divided into system-calibration and user-training phases across six runs in total (20 trials per movement class per run, presented in random order). The first two runs were executed without active feedback to fit a CSP model combined with Linear Discriminant Analysis (CSP+LDA), whereas the remaining four runs incorporated real-time visual feedback. Aligned to cue onset (*t* = 0 s), each trial followed this structure (see Figure 2, middle row):

- Pre-Cue Fixation and Acoustic Warning (*t* = *−*2 s to 0 s): Each trial began with a black screen and a central fixation cross. At *t* = *−*1 s (1 s prior to cue onset), a brief acoustic warning tone sounded to alert the participant.
- Cue Presentation (*t* = 0 s to 1.25 s): A directional arrow (pointing left or right) appeared alongside the fixation cross for 1.25 s to instruct the participant to initiate the corresponding motor imagery.
- Sustained Imagery and Online Feedback (*t* = 1.25 s to 5 s): While the participant sustained motor imagery until *t* = 5 s, a dynamic horizontal bar was rendered on screen (during the four feedback runs) whose length reflected the real-time classification output when matching the target class.
- Inter-Trial Rest (*t >* 5 s): At *t* = 5 s, the display cleared to a blank black screen for the inter-trial rest interval.

#### Lee2019

The third dataset was originally published in [35]. It includes data from 54 subjects (mean age 24.2 ± 3.04 years, 23 females). The EEG signals were acquired using 62 Ag/AgCl electrodes according to the international 10-5 system at a sampling rate of 1000 Hz, and the channels were nasion-referenced and grounded to electrode AFz. The experiment consisted of two sessions of MI tasks, in each of which a training and a testing phase were conducted. Each session was analyzed separately; the sessions are referred to as s1 and s2, respectively. Only data from the training phase, which included label information, were used in this study. Each participant performed 100 trials of left vs. right MI (50 trials per class) at each training phase and session. Aligned to cue onset (*t* = 0 s), the trial structure proceeded as follows (see Figure 2, bottom row):

- Pre-Cue Fixation (*t* = *−*3 s to 0 s): A central fixation cross was displayed on a black screen for 3 s.
- Cue / Imagery Phase (*t* = 0 s to 4 s): A directional white arrow (pointing left or right) appeared around the fixation cross and remained visible for 4 s while the participant performed motor imagery without feedback.
- Rest Phase (*t >* 4 s): At *t* = 4 s, the directional cue disappeared and a rest period began.

### 2.2 Preprocessing and Channel Selection

To ensure a robust evaluation of architectural decoding patterns, the continuous EEG data were preprocessed (Figure 1, steps 2 and 3), utilizing standard steps, namely:

1. *Filtering* : The raw signals were filtered using a zero-phase FIR bandpass filter from 1 to 40 Hz. A notch filter was subsequently applied (60 Hz for the Cho2017 and Lee2019 datasets; 50 Hz for the Dreyer2023A dataset) to attenuate electrical power line interference.
2. *Spatial Referencing* : A CAR filter [37] was applied over all electrodes of each dataset’s original recording configuration (64 in Cho2017, 27 in Dreyer2023A, and 62 in Lee2019), before channel selection, to eliminate common-mode noise.
3. *Epoching and Downsampling* : The data were epoched in a synchronized step, extracting a window from 0.5 s to 2.5 s relative to the onset of the motor imagery visual cue. The segmented trials were then downsampled to 128 Hz, except for Lee2019, which was downsampled to 125 Hz.
4. *Temporal Normalization*: Each individual trial was normalized via a channel-wise *z*-score transformation calculated strictly along the time dimension.

After preprocessing, as mentioned at the beginning of the Methods section, only the FC, C and CP electrodes were retained: 27 of 64 in Cho2017, 21 of 27 in Dreyer2023A, and 20 of 62 in Lee2019 (hereafter, the baseline montage). At the end of this procedure, the EEG data of each subject had dimensions (trials × channels × timestamps) 200*×*27*×*256 for Cho2017, 240*×*21*×*256 for Dreyer2023A, and 100 *×* 20 *×* 250 for Lee2019.

### 2.3 Training Scheme and Decoding Algorithms

For each participant, the EEG data were partitioned chronologically using a stratified sequential split: the first 60% of trials were used for training, the subsequent 20% for validation and the final 20% for testing. This ensures that models predict future data based only on past data, mimicking real-world BCI deployment. The validation subset was employed to monitor performance during training and prevent overfitting via early stopping. Subsets were also stratified in terms of left- and right-hand motor imagery targets. To account for variability arising from random weight initialization, each DL model was trained from scratch with 10 different random seeds per subject, and each subject’s accuracy was averaged across seeds.

We evaluated six decoding algorithms. Two classical pipelines served as baselines: CSP+LDA [17], in which spatial filters learned by common spatial patterns feed a linear discriminant analysis classifier, and FBCSP [18], its multi-band extension, which applies CSP within a filter bank of frequency bands. The four DL architectures were EEGNet [21], a compact convolutional network built on temporal and depthwise separable convolutions; ATCNet [22], which integrates attention mechanisms into a temporal convolutional network; the Convolutional Transformer Network (CTNet) [23], which combines convolutional feature extraction with a transformer encoder; and SincNet [38], which learns the cut-off frequencies of its bandpass filters directly from the raw signal. Training specifications for each algorithm are given in the Supplementary Material (see Table S1).

### 2.4 Systematic Isolation and Ablation

To assess whether the evaluated models rely on canonical sensorimotor activity or on other information in the signal, we manipulated the input along two dimensions:

- **Spectral Dimension.** We either isolated the SMR (defined as the *α* + *β* bands from 8.0 to 30.0 Hz) or ablated them, keeping only the out-of-band residual (*δ* + *θ* + *γ*, 1.0–8.0 Hz and 30.0–40.0 Hz; see Figure S1 for the filter responses). After filtering, the signal was rescaled to preserve its total power, so that performance changes are not due to a trivial reduction in signal amplitude.
- **Spatial Dimension.** We either isolated or ablated the five central electrodes (C3, C1, Cz, C2, C4), which we refer to as the SM electrodes. In isolation, all other channels were set to zero; in ablation, the SM electrodes were set to zero and the remaining channels were left intact. No power rescaling was applied in this case.

These data transformations were applied under two experimental schemes. In the TO scheme, models were trained with the full signal (full spectrum and baseline montage); at test time, the input was isolated or ablated to evaluate the dependency of a fully trained network on specific spectral or spatial features. In the TT scheme, models were trained from scratch on the isolated signal and then tested on it, to evaluate to what extent a model constrained to rely on specific neurophysiological information can still learn the task.

By comparing the performance changes of the DL models against the classical baselines along the spectral and spatial dimensions, under both schemes, we can characterize the extent to which each architecture relies on, and can also learn from, canonical sensorimotor features.

### 2.5 Performance Metrics and Statistical Analysis

We quantified the performance of the models for each subject in terms of accuracy, which in the context of MI-BCIs reflects a combination of both the effectiveness of the models in identifying the MI task and the user’s MI proficiency in modulating their brain activity. To account for the well-documented phenomenon of “BCI inefficiency” and to ensure a fair comparative analysis [39], the results of each dataset were stratified into two distinct subject cohorts, defined as follows:

- Total population: includes every subject in each dataset (52 subjects in Cho2017, 60 in Dreyer2023A and 54 in Lee2019), regardless of their baseline performance.
- Top-performing cohort: comprises subjects whose test accuracy under the CSP+LDA baseline pipeline is significantly above chance, where chance is defined by the binomial distribution for the test sample size at a significance level of 0.02 [40]. Using one fixed set of subjects, defined by a single reference model, allows an unbiased comparison between models across all experimental conditions. This criterion yielded 13 subjects for Cho2017, 24 for Dreyer2023A, and 9 for Lee2019 session 2. Lee2019 session 1 was excluded from the following analyses due to the small size of its final subcohort (N = 4).

Given the non-normal distribution of model performance, differences were assessed with two-sided paired permutation tests on the subject-level accuracies [41], using the mean paired difference as the test statistic. Each test used 99,999 random permutations; when the number of possible permutations (2*^N^*) was smaller, as for Cho2017 (*N* = 13) and Lee2019 (*N* = 9 and *N* = 4), all of them were enumerated (exact test). A Bonferroni correction was applied for the six comparisons per dataset and experimental condition (one per model; corrected threshold, 0.05*/*6 *≈* 0.0083). As the effect size, we report ΔAcc, the mean accuracy of the manipulated condition minus that of the reference, on the same 0-1 scale as accuracy (e.g., *−*0.10 is a drop of 10 percentage points); it is negative when the transformation decreases accuracy.

## 3 Results

### 3.1 Baseline Performances and Subject Stratification

Table 1 reports the accuracy of the six models trained and tested on the full spectrum and spatial information EEG signals, for both the total subject population and for the Top-performing cohort. These results constitute the starting point for our analysis, with respect to which everything else was compared. Lee2019 session 1 was excluded due to its small cohort size (*N* = 4). For results across all datasets and subjects, please refer to Table S2 in the Supplementary Material.

**Table 1:** Baseline classification accuracy of the six decoding models on the full signal, before any ablation or isolation. Results are grouped by dataset (Cho2017, Dreyer2023A, and Lee2019s2), with the total number of subjects and Top-performing cohort size indicated below each dataset name. For each dataset, the two classical pipelines (CSP+LDA, FBCSP) and the four DL architectures (EEGNet, CTNet, ATCNet, SincNet) are listed alongside their number of trainable parameters, which varies across datasets due to differences in the number of input channels. Accuracy is reported as the mean *±* standard deviation of the test-set accuracy across subjects, for both the total population and the top-performing cohort.

| Dataset | Model (# params) | Total population | Top-performing |
|---|---|---|---|
| Cho2017<br>(*N* = 52, top *N* = 13) | CSP+LDA (113) | 0.62 ± 0.17 | 0.89 ± 0.11 |
|  | FBCSP (561) | 0.65 ± 0.18 | 0.88 ± 0.13 |
|  | EEGNet (1794) | 0.68 ± 0.16 | 0.89 ± 0.13 |
|  | CTNet (26818) | 0.62 ± 0.17 | 0.84 ± 0.16 |
|  | ATCNet (113050) | 0.63 ± 0.18 | 0.88 ± 0.15 |
|  | SincNet (642050) | 0.70 ± 0.17 | 0.91 ± 0.13 |
| Dreyer2023A<br>(*N* = 60, top *N* = 24) | CSP+LDA (89) | 0.63 ± 0.14 | 0.77 ± 0.10 |
|  | FBCSP (441) | 0.67 ± 0.15 | 0.78 ± 0.14 |
|  | EEGNet (1698) | 0.65 ± 0.12 | 0.72 ± 0.13 |
|  | CTNet (26722) | 0.58 ± 0.10 | 0.63 ± 0.12 |
|  | ATCNet (112858) | 0.62 ± 0.12 | 0.68 ± 0.14 |
|  | SincNet (549698) | 0.70 ± 0.14 | 0.80 ± 0.13 |
| Lee2019s2<br>(*N* = 54, top *N* = 9) | CSP+LDA (85) | 0.58 ± 0.18 | 0.91 ± 0.05 |
|  | FBCSP (421) | 0.66 ± 0.15 | 0.87 ± 0.12 |
|  | EEGNet (1682) | 0.59 ± 0.12 | 0.73 ± 0.14 |
|  | CTNet (26706) | 0.53 ± 0.08 | 0.63 ± 0.14 |
|  | ATCNet (112826) | 0.54 ± 0.11 | 0.67 ± 0.17 |
|  | SincNet (534306) | 0.61 ± 0.16 | 0.83 ± 0.19 |

Analyzing the total population performance across the three datasets (*N* = 52 for Cho2017, *N* = 60 for Dreyer2023A, *N* = 54 for Lee2019s2), we observe that the classical CSP+LDA baseline achieved low average performance, only roughly ten points above chance level (0.62*±*0.17 for Cho2017, 0.63*±*0.14 for Dreyer2023A and 0.58 *±* 0.18 for Lee2019s2). Similarly, DL networks ranged between 0.62 and 0.70 for Cho2017, and between 0.58 and 0.70 for Dreyer2023A, and between 0.53 and 0.61 for Lee2019s2. This grouping conflates model performance with the proficiency of subjects in effectively modulating their rhythms, obscuring the true feature-extraction capabilities of the models by mixing high-performing subjects with participants who cannot generate distinct neural patterns. To disentangle these two factors, we focused on the Top-performing cohort defined in Section 2.5 (*N* = 13 for Cho2017, *N* = 24 for Dreyer2023A and *N* = 9 for Lee2019s2).

When evaluating the Top-performing cohort, distinct dataset-dependent patterns emerged (Table 1, Top-performing column). In Cho2017, all DL architectures achieved strong baseline decoding, with SincNet exceeding 0.90 accuracy. By contrast, in both Dreyer2023A and Lee2019s2, classical spatial-filtering baselines (CSP+LDA and FBCSP) held a clear advantage over standard convolutional and attention-based networks, most notably ATCNet and CTNet, which remained below 0.69, whereas SincNet was the only DL model to reach performance levels comparable to the classical methods. It is worth noting that the Top-performing cohort is selected based on CSP+LDA, so a bias in its favor is to be expected.

### 3.2 Influence of *α* + *β* Rhythms on Model Decoding Capability

In order to understand to what extent classical functional sensorimotor rhythms (*α* + *β*) drive MI-BCI decoding, we systematically compared performance under *α* +*β* ablation and isolation against the full-spectrum baseline. Figure 3 shows that this influence was strongly dependent on the dataset, rather than a universal property of the paradigm. In Cho2017, forcing the models to decode strictly from *α* + *β* led to a severe drop in performance for all six architectures, all of which performed near chance (Figure 3 a, top). In contrast, ablating *α* + *β* produced no significant loss for CSP+LDA, EEGNet, CTNet, ATCNet, or SincNet, which maintained accuracies almost identical to their full-spectrum baselines. This suggested that, in this dataset, the models based their decisions on information outside *α* + *β*.

**Figure 3:**
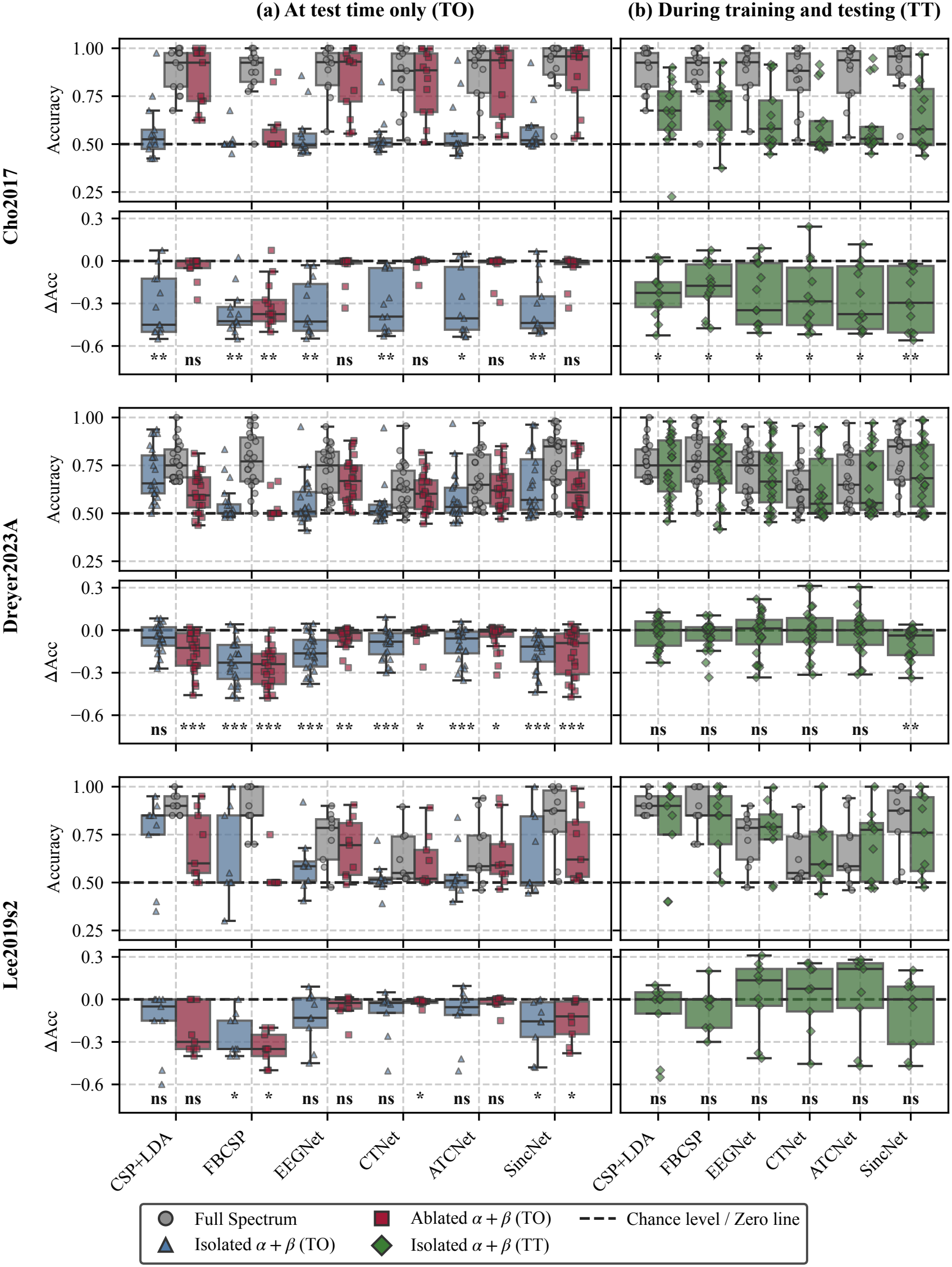
Effect of spectral ablation and isolation on decoding accuracy in the Top-performing cohort. Rows correspond to datasets and for each dataset the upper panel shows accuracy and the lower panel shows the per-subject change in accuracy (ΔAcc) relative to the full-spectrum baseline. Within each panel, models are grouped along the horizontal axis. (a) At TO: models trained on the full spectrum were tested on the signal isolated to *α* + *β* (blue) or with *α* + *β* ablated (red), and compared with the full-spectrum baseline (grey). (b) At TT: models trained from scratch on the isolated *α* + *β* signal and tested on it (green), compared with the full-spectrum baseline (grey). Boxes show the median and interquartile range, whiskers extend to 1.5 times the interquartile range, and each marker is one subject. The dashed line marks chance level (0.5) in the accuracy panels and zero change in the ΔAcc panels. Asterisks indicate the result of a paired permutation test against the full-spectrum baseline with Bonferroni correction for six comparisons: ns *p >* 0.0083; * 0.0017 *< p ≤* 0.0083; ** 0.00017 *< p ≤* 0.0017; *** *p ≤* 0.00017. See Table S3 for the numerical values.

This pattern, however, did not generalize to Dreyer2023A or Lee2019s2, where both isolation and ablation induced performance drops in most architectures, suggesting that *α* + *β* carries decodable features that these models actively used. Within this shared pattern, a consistent split emerged between classical and deep architectures. For CSP+LDA, spectral ablation was the most disruptive transformation in Dreyer2023A: CSP+LDA showed no significant drop under *α* + *β* isolation but a highly significant reduction under ablation, suggesting that its performance relied specifically on retaining *α*+*β*, with the remaining bands contributing little. Deep architectures displayed the opposite asymmetry: in both Dreyer2023A and Lee2019s2, spectral *α* + *β* isolation produced a larger mean accuracy drop than ablation for EEGNet, CTNet, and ATCNet (e.g., Dreyer2023A EEGNet: ΔAcc = *−*0.16 under isolation vs. *−*0.05 under ablation; Lee2019s2 EEGNet: *−*0.13 vs. *−*0.05; see Table S3 in Supplementary Material), while SincNet showed similar or slightly larger drops under isolation. This suggested that deep networks extracted usable information from *α* + *β* but relied on combining it with complementary information across the spectrum; restricting models to *α* + *β* removed this context and impaired performance more severely than ablating *α* + *β* altogether.

While TO transformations revealed what unconstrained models rely on, it remained unclear whether they could still decode motor imagery when trained and tested (TT) strictly on canonical sensorimotor bands. To address this, we trained each architecture from scratch on isolated *α* + *β* signals and tested it on the same signals. Then, we evaluated to what extent the accuracy lost by isolation in TO was restored if constraints were imposed already during training, as in TT. We found that performance metrics under TT were highly heterogeneous across datasets and resisted simple dataset-level generalizations. In Cho2017, all six models showed a significant deficit relative to their full-spectrum baselines (Figure 3 b), suggesting that *α* + *β* lacks sufficient discriminative signal in this dataset. In Lee2019s2, no model differed significantly from its full-spectrum baseline, although the mean differences were not negligible for CSP+LDA (ΔAcc = *−*0.11) and SincNet (*−*0.09); with *N* = 9, statistical power is limited. The same was true in general for Dreyer2023A, where only SincNet retained a significant deficit while the remaining five models showed no group-level difference from baseline. This result, however, does not imply uniform behavior: group-level mean differences were close to zero (mean ΔAcc within *±*0.04 for those five models; see Table S3 in Supplementary Material), and individual-subject changes in Dreyer2023A were heterogeneous, with some subjects improving and others declining relative to baseline (Figure 3 b). A non-significant group-level test is compatible with this heterogeneity, since changes in opposite directions can cancel out on average; it should not be read as evidence that training on the isolated *α* + *β* signal had no effect on individual subjects. Differences across datasets in cue presentation and persistence, and in the availability of continuous feedback, may contribute to this variability.

### 3.3 Influence of the Sensorimotor Electrodes on Model Decoding Capability

We now turn our attention to the systematic assessment of the role of sensorimotor (SM) electrodes in the decoding of MI by the models. We applied the same TO scheme to each trained model, now manipulating the electrodes instead of the frequency bands. Isolation and ablation of the SM electrodes were performed as described in Section 2.4.

Restricting decoding to the isolated SM electrodes alone produced a performance drop for essentially every architecture and dataset (Figure 4 a). This downward tendency appeared across both classical pipelines (CSP+LDA, FBCSP) and deep networks. The mean accuracy drop under isolation was larger than under ablation for every model in Cho2017 and for the DL models in Dreyer2023A, whereas for CSP+LDA and FBCSP in Dreyer2023A both transformations produced similar drops (e.g., Cho2017 SincNet: ΔAcc = *−*0.33 under isolation vs. *−*0.05 under ablation; Dreyer2023A EEGNet: *−*0.16 vs. *−*0.07; see Table S4). This asymmetry is not necessarily evidence of SM-specific reliance: the number of available channels dropped from 27 to 5 in Cho2017, from 21 to 5 in Dreyer2023A, and from 20 to 5 in Lee2019, a reduction severe enough to demand strong generalization from any architecture, regardless of whether the SM electrodes carry privileged information. In Lee2019s2, many comparisons did not reach significance, which likely reflects the smaller sample (*N* = 9); the direction of the effects was preserved for the DL models, with isolation producing drops comparable to those in the other datasets.

**Figure 4:**
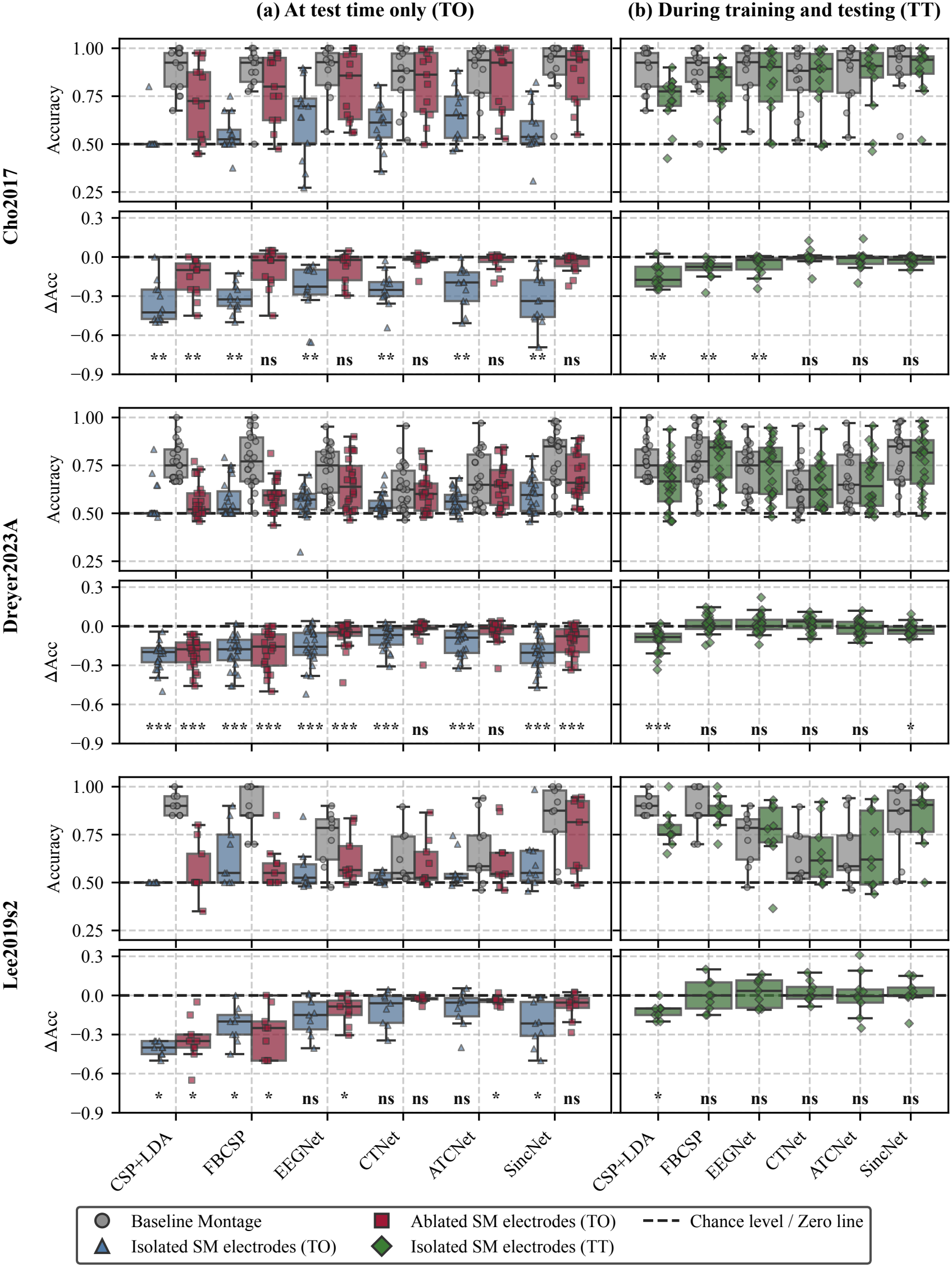
Effect of spatial ablation and isolation on decoding accuracy in the Top-performing cohort. Rows correspond to datasets and for each dataset the upper panel shows accuracy and the lower panel shows the per-subject change in accuracy (ΔAcc) relative to the baseline montage. Within each panel, models are grouped along the horizontal axis. (a) At TO: models trained on the baseline montage were tested with only the five sensorimotor (SM) electrodes kept (blue) or with those electrodes ablated (red), and compared with the baseline montage (grey). (b) At TT: models trained from scratch on the five SM electrodes only and tested on them (green), compared with the baseline montage (grey). Boxes show the median and interquartile range, whiskers extend to 1.5 times the interquartile range, and each marker is one subject. The dashed line marks chance level (0.5) in the accuracy panels and zero change in the ΔAcc panels. Asterisks indicate the result of a paired permutation test against the baseline montage with Bonferroni correction for six comparisons: ns *p >* 0.0083; * 0.0017 *< p ≤* 0.0083; ** 0.00017 *< p ≤* 0.0017; *** *p ≤* 0.00017. See Table S4 for the numerical values.

Ablation, which removed the same five channels while leaving 22, 16 and 15 channels intact in Cho2017, Dreyer2023A and Lee2019s2, was a less drastic transformation than isolation. In Cho2017, only CSP+LDA showed a significant drop under ablation of the SM electrodes (*p* = 0.0005); FBCSP and all four DL architectures did not differ significantly from their baseline montage. In Dreyer2023A, the picture was more mixed: CSP+LDA, FBCSP, EEGNet, and SincNet all showed significant drops under ablation, while CTNet and ATCNet did not. Lee2019s2 followed a similar mixed pattern (significant drops for CSP+LDA, FBCSP, EEGNet, and ATCNet; none for CTNet and SincNet). Taken together, these results indicated that reliance on the SM electrodes specifically is neither a fixed property of classical spatial filters nor uniformly avoided by deep architectures; it depends on the dataset.

As in the spectral analysis, we next conducted the TT scheme using exclusively the SM electrodes (Figure 4 b). Compared with the spectral domain, fewer models showed a deficit under TT constraints in Cho2017 (three of six models instead of all six), while in Dreyer2023A and Lee2019s2 deficits were similarly infrequent; overall, training on the SM electrodes alone largely matched baseline performance. Throughout all datasets and DL models, differences from baseline were either non-significant or small (at most 6 accuracy points). CSP+LDA, on the other hand, exhibited a more consistent performance drop in this context. However, we note that in Lee2019s2 and Dreyer2023A, some of the DL models, such as CTNet and ATCNet, had a lower baseline than CSP+LDA to begin with, so they had less room to decline before reaching chance level. These results therefore indicate that DL models can largely match their own baseline using only the SM electrodes, not that they exploit these electrodes better than CSP+LDA.

## 4 Discussion

The use of automated methods trained on complex high-dimensional signals in contexts such as rehabilitation imposes the need to understand not only how well the MI task is decoded, but also how such decoding was actually performed. This poses challenges in MI-BCI systems based on machine learning models, where the underlying drivers of the system’s decoding capability cannot be readily identified by human observers. While it is tempting to choose a method based on how accurately its predictions match the instructions given to the participant, tracking whether the cortical patterns encoding MI drive the decision is also relevant for certain MI-BCI applications. Persistent instructions during the decoding period and the presence of feedback, among other factors, may create spurious correlations that DL models are known to pick up via shortcut learning [27, 28]. The danger of shortcut learning is that models that rely on spurious correlations usually perform well on the test set (which shares the statistical dependencies of the training data), yet fail catastrophically and without warning upon deployment once those correlations vanish. In MI-BCI, a system driven by residual signatures from visual cues, feedback, or non-neural artifacts will not only fail when those experimental cues are absent, but also undermine clinical efficacy: effective motor rehabilitation requires reinforcing genuine neural modulation within physiological sensorimotor bands (*α* and *β*), meaning that decoders relying on non-physiological features fail to engage target motor circuits and render closed-loop therapy ineffective despite high nominal accuracy. It is hence of vital importance for the deployment of automated solutions to understand what drives model decisions and how dataset construction, model architecture, and training procedures interact to determine what an algorithm ultimately decodes.

In this work we have taken a significant step in this direction, performing a systematic study of model behavior across three different datasets and experimental protocols. We evaluated two dimensions, spectral and spatial, and found that automated MI detection cannot simply be assumed to decode information that is presumed to be relevant for rehabilitation. By means of ablation and isolation studies, we found that, in some datasets, models base their decisions largely on information outside the classical bands or cortical areas. This raises a warning when it comes to MI-BCI for rehabilitation. Taken together, the results of the *α* and *β* band ablation and isolation experiments suggest that performance emerges from a distributed, multi-band combination whose composition depends on the architecture and the dataset at play. Furthermore, restricting the signal to the canonical bands or electrode set before training does not by itself ensure that models rely on sensorimotor activity: in Dreyer2023A and Lee2019s2, most models trained on the isolated *α* + *β* signal did not differ significantly from their baselines, yet this band also contains activity unrelated to MI (see below), so a spurious correlation, if present, may not be trivial to remove by simple isolation.

The results we observe across both DL and classical methods raise a point that merits discussion: the potential role of protocol-driven confounds. A pooled analysis of protocol characteristics (a linear mixed-effects model across datasets, with feedback regime and cue type as fixed effects; see Table S5 in Supplementary Material) showed that cue modality (arrow vs. word cues) was strongly associated with ΔAcc in the isolated conditions, both for TO and TT schemes, an effect that cannot be separated from dataset identity given the perfect confound between protocol and dataset. One plausible contributing mechanism is that sustained or persistent visual cue presentation generates engagement of the visual cortex distinct from sensorimotor processing, as recently shown in [42]. Critically, occipital alpha-band activity associated with visual attention allocation overlaps in frequency with the *α* rhythm we studied here as part of the *α* + *β* band [43]. On the other hand, the persistent presence of words indicating which hand participants should imagine moving may drive activity in language areas such as Broca’s area, which is much closer to the motor cortex and may leak into the signal measured by the sensorimotor electrodes. Datasets differ not only in cue symbols (arrow vs. word) but also in how long the cue persists on screen and whether continuous visual feedback is subsequently presented, which could modulate sustained visual engagement differently across protocols. Our results suggest that protocol design plays a crucial role in whether models trained downstream rely on trustworthy neurophysiological decoding.

The conducted study is not without limitations, and indeed opens up several avenues of future research. First, data ablation in the spectral and spatial domains could not be conducted in an equivalent manner. While in the spectral domain care was taken to preserve the total signal power through explicit rescaling, in the spatial domain, channels were set to zero. There is no trivial solution to this problem, and this leads to a methodological asymmetry that limits direct comparison of effect magnitudes between the two domains. Second, our main analysis focused on subjects decoded above chance by CSP+LDA (Top-performing cohort), which allows a uniform comparison across DL architectures but favors CSP+LDA by construction. Reliance on SMR may differ in subjects with weaker modulation, precisely where DL has been proposed to provide the largest benefit [26]. Third, samples were small (*N* = 13, 24 and 9) and Lee2019s1 (*N* = 4) could not be analyzed. Thus, some differences between datasets, and several non-significant results in Lee2019s2, may reflect limited statistical power. Finally, all results were obtained with a single preprocessing pipeline (CAR, 1–40 Hz bandpass, 128 Hz, or 125 Hz for Lee2019), and we did not assess whether these conclusions depend on that choice.

The above-mentioned observations point toward two concrete future directions. First, disentangling protocol-driven confounds (cue modality, cue persistence, feedback presence) from sensorimotor reliance will likely require purpose-built datasets that vary these protocol dimensions independently of one another, rather than relying on post-hoc comparison across datasets where they are inherently confounded. The approach adopted here can only report macro-level associations, not isolate causal protocol effects. In this sense, having large datasets with a substantial period of controlled fixation, without cue or feedback information, would be invaluable. Second, developing automated models for MI detection that are physiologically sound and clinically relevant requires coordinated work on three fronts: dataset construction, model design and model training. Our results show how these three axes are interlinked, and how the statistical nature of these methods often precludes mitigating problems if they have not been considered during the design phase of the experiments.

To conclude, we believe the results presented here represent a strong warning when developing automated MI-BCI systems in settings with physiological requirements based on current publicly available databases. High decoding accuracy cannot be assumed to reflect the sensorimotor activity on which rehabilitation applications rely. If these models are employed at all, careful evaluation beyond mean performance becomes paramount [44]. These results are also a strong call for the community to work towards the creation of reliable experimental protocol standards for the neurophysiological drivers on which BCI-based rehabilitation relies. This discussion should involve multiple actors, representing the different stages of development of BCI systems, from data acquisition and model design to clinical deployment.

## Acknowledgments

The authors would like to thank Argentina’s national research council (CONICET) for supporting this work.

## Author contributions

Bruno J. Zorzet: Conceptualization, Methodology, Software, Validation, Formal Analysis, Investigation, Data Curation, Visualization, Writing – Original Draft. Victoria Peterson: Formal Analysis, Methodology, Conceptualization, Supervision, Writing – Review & Editing. Diego H. Milone: Formal Analysis, Methodology, Conceptualization, Supervision, Writing – Review & Editing. Rodrigo Echeveste: Formal Analysis, Methodology, Conceptualization, Supervision, Writing – Review & Editing.

## Ethical statement

This study used only publicly available, anonymized EEG datasets. No new data were collected. The original data collection procedures were approved by the respective institutional ethics committees, as described in the original publications [33–35].

## Data availability

All datasets used in this study are publicly available. The Cho2017 dataset can be accessed via GigaScience [33], the Dreyer2023A dataset is available through Scientific Data [34], and the Lee2019 dataset is accessible via GigaScience and the OpenBMI toolbox [35]. To support benchmark transparency and reproducibility, the complete codebase, data processing pipelines, and pre-trained model weights are publicly available at https://github.com/bzorzet98/mi-neurophysiological-interpretability.

## Supplementary material

**Supplementary Material**. Learning rates, filter frequency responses, baseline accuracy of the six decoders in all subject cohorts, accuracy and significance under *α* + *β* and sensorimotor-electrode isolation and ablation, and protocol mixed-effects model.

