## Supplementary Material for "Understanding to what extent machine learning models for motor imagery decoding base their predictions on trustworthy neurophysiological markers"

#### S1 Training Specifications

To identify optimal hyperparameter configurations while maintaining computational feasibility, hyperparameter search was conducted on a representative subset of subjects from the Top-performing cohort rather than on the full datasets. This choice was deliberate rather than incidental: given the well-documented phenomenon of BCI illiteracy, a subset of subjects in the unstratified population performs at or near chance level regardless of model configuration. Conducting the hyperparameter search over the full, unstratified population would risk optimizing against a validation signal dominated by subjects for whom no hyperparameter configuration can substantially improve decoding, biasing the selected configuration away from what best serves subjects for whom the task is genuinely learnable. Restricting the search to the top-performing cohort, the same population subsequently used for the main comparative analysis, mitigates this risk, at the cost of not independently validating hyperparameters for lower-performing subjects. For Lee2019, owing to the small number of subjects in the Top-performing cohort ($N = 4$ and 9 for sessions 1 and 2), the search used all of them. All DL models were trained using the Adam optimizer with standard settings ($\beta_1 = 0.9$, $\beta_2 = 0.999$, $\epsilon = 10^{-8}$) and a weight decay of 0.001. Preliminary evaluations with alternative weight decay values yielded negligible performance gains, so these values were discarded. Candidate parameters were selected based on validation accuracy combined with visual inspection of training loss curves, ensuring trajectory stability given the limited per-subject validation split (20%). The initial grid search evaluated learning rates $lr \in \{1 \times 10^{-5}, 5 \times 10^{-5}, 1 \times 10^{-4}, 5 \times 10^{-4}, 1 \times 10^{-3}\}$, batch sizes $\in \{32, 200\}$, and the maximum number of epochs $\in \{1000, 2500\}$. Initial trials on ATCNet (across the Cho2017 and Dreyer2023A datasets) demonstrated that a batch size of 200 significantly reduced gradient noise and yielded superior convergence stability in both training and validation loss curves. Consequently, subsequent searches were streamlined by fixing the batch size to 200 and maximum epochs to 2500, focusing tuning primarily on the learning rate. The resulting optimal learning rate configurations across all models, datasets, and experimental conditions are detailed in Table S1.

#### S2 Filter Responses for Spectral Dimension Analysis

Prior to spectral manipulation, raw EEG signals underwent baseline preprocessing using the MNE library [1], consisting of a 1–40 Hz bandpass filter and notch filtering to constrain input spectral content. To perform spectral isolation and ablation, digital Butterworth filters (4th-order initial design) were applied sequentially using `scipy.signal.sosfiltfilt`. Because `sosfiltfilt` performs zero-phase forward-backward filtering, the effective filter order is doubled (equivalent to an 8th-order response), resulting in steeper transition bands and doubled magnitude attenuation in decibels ($20 \log_{10} |H(f)|^2$).

Figure S1 details the effective composite frequency responses across experimental conditions:

- $\alpha + \beta$ Isolation ($\alpha + \beta$): A bandpass filter bounded at $[8.0, 30.0]$ Hz was cascaded with two bandstop filters targeting the delta/theta ($[1.0, 7.5]$ Hz) and gamma ($[30.5, 45.0]$ Hz) frequency ranges.
- $\alpha + \beta$ Ablation ($\delta + \theta + \gamma$): A bandstop filter was applied over $[8.0, 30.0]$ Hz to suppress $\alpha$ and $\beta$ dynamics while retaining low- and high-frequency content.

The stopband edges (7.5 and 30.5 Hz) were placed 0.5 Hz outside the passband edges (8.0 and 30.0 Hz), leaving a transition band between the retained and the removed ranges. The bands reported in

**Table S1:** Learning rates selected via hyperparameter search for each decoding model and experimental condition. Only the four deep learning (DL) architectures are listed, as the two classical pipelines (CSP+LDA and FBCSP) do not require learning rate tuning. Rows are grouped into three experimental blocks. The first block (*Full spectrum / baseline montage, TO*) corresponds to models trained on the full spectral range (1–40 Hz) and the frontocentral–central–centroparietal (FC/C/CP) electrode montage, which serve as the reference baseline for all subsequent analyses; learning rates in this block are shared across both the test-time-only (TO) spectral and spatial experiments, since the same trained models are reused. The second block ($\alpha + \beta$ *isolation, TT*) lists the learning rates for models retrained from scratch on the isolated $\alpha + \beta$ band (8–30 Hz) under the training-and-testing (TT) scheme. The third block (*SM electrode isolation, TT*) lists the learning rates for models retrained from scratch using only the five sensorimotor (SM) electrodes (C3, C1, Cz, C2, C4). For each architecture and dataset, the optimal learning rate was selected based on validation accuracy averaged across subjects, from a grid search over $\{1 \times 10^{-5},\ 5 \times 10^{-5},\ 1 \times 10^{-4},\ 5 \times 10^{-4},\ 1 \times 10^{-3}\}$. All other training hyperparameters were kept fixed across experiments and are described in Section S1.

| Dataset | EEGNet | CTNet | ATCNet | SincNet |
| --- | --- | --- | --- | --- |
| *Full spectrum / baseline montage, TO* | | | | |
| Cho2017 | $5 \times 10^{-4}$ | $5 \times 10^{-4}$ | $5 \times 10^{-4}$ | $5 \times 10^{-5}$ |
| Dreyer2023A | $1 \times 10^{-4}$ | $1 \times 10^{-4}$ | $1 \times 10^{-4}$ | $5 \times 10^{-5}$ |
| Lee2019s1 | $5 \times 10^{-4}$ | $1 \times 10^{-4}$ | $1 \times 10^{-4}$ | $5 \times 10^{-5}$ |
| Lee2019s2 | $1 \times 10^{-4}$ | $5 \times 10^{-5}$ | $5 \times 10^{-5}$ | $1 \times 10^{-5}$ |
| $\alpha + \beta$ *isolation, TT* | | | | |
| Cho2017 | $1 \times 10^{-4}$ | $1 \times 10^{-4}$ | $1 \times 10^{-4}$ | $1 \times 10^{-5}$ |
| Dreyer2023A | $5 \times 10^{-4}$ | $1 \times 10^{-4}$ | $5 \times 10^{-5}$ | $1 \times 10^{-5}$ |
| Lee2019s1 | $1 \times 10^{-4}$ | $5 \times 10^{-5}$ | $5 \times 10^{-5}$ | $5 \times 10^{-5}$ |
| Lee2019s2 | $1 \times 10^{-4}$ | $5 \times 10^{-5}$ | $5 \times 10^{-5}$ | $1 \times 10^{-5}$ |
| *SM electrode isolation, TT* | | | | |
| Cho2017 | $1 \times 10^{-5}$ | $1 \times 10^{-4}$ | $1 \times 10^{-4}$ | $1 \times 10^{-5}$ |
| Dreyer2023A | $1 \times 10^{-4}$ | $1 \times 10^{-4}$ | $1 \times 10^{-4}$ | $5 \times 10^{-5}$ |
| Lee2019s1 | $1 \times 10^{-4}$ | $5 \times 10^{-5}$ | $5 \times 10^{-5}$ | $1 \times 10^{-5}$ |
| Lee2019s2 | $1 \times 10^{-4}$ | $5 \times 10^{-5}$ | $1 \times 10^{-4}$ | $1 \times 10^{-5}$ |

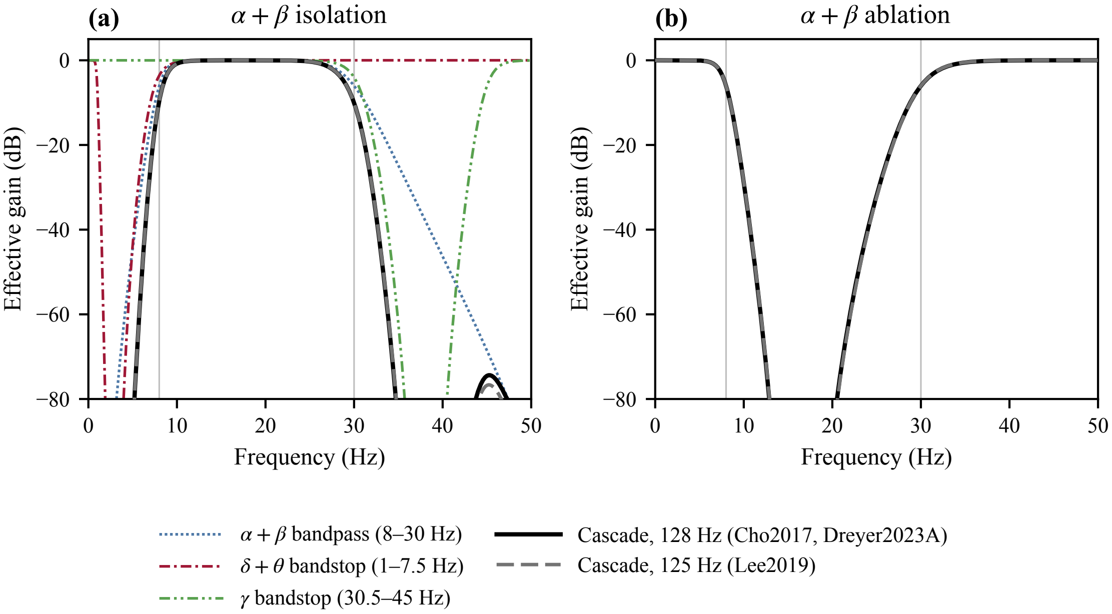


**Figure S1:** Effective frequency response of spectral manipulation filters. (a) Spectral isolation condition ($\alpha + \beta$), showing the individual filter stages (thin dotted and dash-dotted lines) and the composite cascaded response (thick solid and dashed lines) combining an 8–30 Hz bandpass with 1–7.5 Hz and 30.5–45 Hz bandstop filters. (b) Spectral ablation condition ($\delta + \theta + \gamma$), showing the response for the 8–30 Hz bandstop filter. Both panels depict effective zero-phase responses (`sosfiltfilt`). Overlaid curves show consistent filter performance across dataset sampling frequencies (128 Hz for Cho2017 / Dreyer2023A vs. 125 Hz for Lee2019).

the main text (1.0–8.0 Hz and 30.0–40.0 Hz) are therefore nominal definitions of the ranges that were removed or retained.

To preserve total signal power following band-limiting, filtered signals were rescaled on a per-channel and per-trial basis. Let $x(t)$ represent the original wideband trial signal and $x_f(t)$ represent the band-limited filtered signal. The power-preserved signal $\tilde{x}_f(t)$ is defined as:

$$\tilde{x}_f(t) = x_f(t) \cdot \sqrt{\frac{P_x}{P_{x_f}}} \tag{S1}$$

where $P_x$ and $P_{x_f}$ denote the signal power (variance or mean squared amplitude) of $x(t)$ and $x_f(t)$, respectively. Because the baseline 1–40 Hz preprocessing step already removes content above 40 Hz, the portion of the $\gamma$ stop-band filter extending beyond 40 Hz (Figure S1 a) acts on a frequency range with no remaining signal content from the original recording.

#### S3 Full-Cohort Baseline Classification Accuracy

Table S2 reports baseline classification accuracy (1–40 Hz full spectrum and baseline montage) across all six model architectures and four dataset cohorts. While the main text focuses on the Top-performing cohort (Cho2017, Dreyer2023A, and Lee2019s2), Table S2 provides the results for all three subject cohorts:

- Total population: Full unselected subject cohorts (Cho2017 $N = 52$, Dreyer2023A $N = 60$, Lee2019 $N = 54$).
- Top-performing: Fixed benchmark cohort thresholded via CSP+LDA baseline accuracy (Cho2017 $N = 13$, Dreyer2023A $N = 24$, Lee2019 s1 $N = 4$, Lee2019 s2 $N = 9$).
- Intra-model top: for each model independently, the subjects whose accuracy is significantly above chance (binomial test, $\alpha = 0.02$), so the number and identity of subjects differ across models. This cohort is not used in the main analyses and is provided as additional material.

**Table S2:** Extended baseline classification accuracy across all subject cohorts. Results are grouped by dataset (Cho2017, Dreyer2023A, Lee2019s1 and Lee2019s2); the heading of each block gives the total number of subjects and the size of the Top-performing cohort. For each dataset, the two classical pipelines (CSP+LDA, FBCSP) and the four DL architectures (EEGNet, CTNet, ATCNet, SincNet) are listed with their number of trainable parameters (Params), which varies across datasets due to differences in the number of input channels. Three subject cohorts are reported: *Total population*, comprising all subjects in each dataset; *Top-performing*, the fixed reference cohort defined by subjects significantly above chance under the CSP+LDA baseline, used consistently across all analyses in the main paper; and *Intra-model top*, comprising the top-performing subjects per model, defined as those whose test accuracy exceeds chance level according to the binomial distribution at $\alpha = 0.02$. Accuracy is reported as mean $\pm$ standard deviation of the test-set accuracy across subjects (no standard deviation is given when $N = 1$). $N$ is the number of subjects in the Intra-model top cohort.

| Model | Params | Total population | Top-performing | Intra-model top | |
| --- | --- | --- | --- | --- | --- |
| | | Acc. | Acc. | Acc. | $N$ |
| **Cho2017 (**$N_{\text{total}} = 52$**,** $N_{\text{top}} = 13$**)** | | | | | |
| CSP+LDA | 113 | $0.62 \pm 0.17$ | $0.89 \pm 0.11$ | $0.89 \pm 0.11$ | 13 |
| FBCSP | 561 | $0.65 \pm 0.18$ | $0.88 \pm 0.13$ | $0.84 \pm 0.11$ | 20 |
| EEGNet | 1794 | $0.68 \pm 0.16$ | $0.89 \pm 0.13$ | $0.85 \pm 0.11$ | 20 |
| CTNet | 26818 | $0.62 \pm 0.17$ | $0.84 \pm 0.16$ | $0.91 \pm 0.08$ | 12 |
| ATCNet | 113050 | $0.63 \pm 0.18$ | $0.88 \pm 0.15$ | $0.89 \pm 0.11$ | 15 |
| SincNet | 642050 | $0.70 \pm 0.17$ | $0.91 \pm 0.13$ | $0.85 \pm 0.12$ | 24 |
| **Dreyer2023A (**$N_{\text{total}} = 60$**,** $N_{\text{top}} = 24$**)** | | | | | |
| CSP+LDA | 89 | $0.63 \pm 0.14$ | $0.77 \pm 0.10$ | $0.77 \pm 0.10$ | 24 |
| FBCSP | 441 | $0.67 \pm 0.15$ | $0.78 \pm 0.14$ | $0.79 \pm 0.11$ | 29 |
| EEGNet | 1698 | $0.65 \pm 0.12$ | $0.72 \pm 0.13$ | $0.79 \pm 0.07$ | 22 |
| CTNet | 26722 | $0.58 \pm 0.10$ | $0.63 \pm 0.12$ | $0.77 \pm 0.08$ | 9 |
| ATCNet | 112858 | $0.62 \pm 0.12$ | $0.68 \pm 0.14$ | $0.78 \pm 0.08$ | 17 |
| SincNet | 549698 | $0.70 \pm 0.14$ | $0.80 \pm 0.13$ | $0.80 \pm 0.10$ | 33 |
| **Lee2019s1 (**$N_{\text{total}} = 54$**,** $N_{\text{top}} = 4$**)** | | | | | |
| CSP+LDA | 85 | $0.56 \pm 0.13$ | $0.86 \pm 0.06$ | $0.86 \pm 0.06$ | 4 |
| FBCSP | 421 | $0.62 \pm 0.18$ | $0.94 \pm 0.05$ | $0.92 \pm 0.06$ | 10 |
| EEGNet | 1682 | $0.60 \pm 0.14$ | $0.79 \pm 0.16$ | $0.86 \pm 0.05$ | 6 |
| CTNet | 26706 | $0.53 \pm 0.08$ | $0.54 \pm 0.04$ | 0.89 | 1 |
| ATCNet | 112826 | $0.55 \pm 0.11$ | $0.60 \pm 0.18$ | $0.89 \pm 0.05$ | 3 |
| SincNet | 534306 | $0.61 \pm 0.14$ | $0.83 \pm 0.13$ | $0.87 \pm 0.07$ | 7 |
| **Lee2019s2 (**$N_{\text{total}} = 54$**,** $N_{\text{top}} = 9$**)** | | | | | |
| CSP+LDA | 85 | $0.58 \pm 0.18$ | $0.91 \pm 0.05$ | $0.91 \pm 0.05$ | 9 |
| FBCSP | 421 | $0.66 \pm 0.15$ | $0.87 \pm 0.12$ | $0.89 \pm 0.07$ | 12 |
| EEGNet | 1682 | $0.59 \pm 0.12$ | $0.73 \pm 0.14$ | $0.86 \pm 0.04$ | 5 |
| CTNet | 26706 | $0.53 \pm 0.08$ | $0.63 \pm 0.14$ | 0.90 | 1 |
| ATCNet | 112826 | $0.54 \pm 0.11$ | $0.67 \pm 0.17$ | $0.92 \pm 0.03$ | 2 |
| SincNet | 534306 | $0.61 \pm 0.16$ | $0.83 \pm 0.19$ | $0.94 \pm 0.06$ | 6 |

#### S4 Numerical Results of the Spectral and Spatial Experiments

To complement the main text, this section provides the numerical summaries of the spectral (Table S3) and spatial (Table S4) experiments for the Top-performing cohort, both at test time only (TO) and during training and testing (TT). For each manipulation, the tables report the mean accuracy ($\pm$ SD), $\Delta$Acc (the mean paired accuracy difference, manipulated minus reference), and the significance (Sig.) of a paired permutation test against the corresponding baseline.

**Table S3:** Numerical summary of spectral transformation experiments for the Top-performing cohort. Mean classification accuracy (± SD) and ΔAcc are reported for the six decoding architectures and four dataset cohorts (Cho2017: $N = 13$; Dreyer2023A: $N = 24$; Lee2019s1: $N = 4$; Lee2019s2: $N = 9$). Numbers of trainable parameters are given in Table S2. Performance columns compare the full-spectrum baseline against three spectral manipulations: TO $\alpha + \beta$ isolation (models trained on the full spectrum and tested on the isolated $\alpha + \beta$ band), TO $\alpha + \beta$ ablation (models trained on the full spectrum and tested with $\alpha + \beta$ removed), and TT $\alpha + \beta$ isolation (models retrained and tested exclusively on the isolated $\alpha + \beta$ band). ΔAcc denotes the mean accuracy of the manipulated condition minus the full-spectrum baseline; negative values indicate a performance drop. Significance of a paired permutation test against the full-spectrum baseline with Bonferroni correction for six comparisons is reported in the Sig. columns: ns $p > 0.0083$; * $0.0017 < p \leq 0.0083$; ** $0.00017 < p \leq 0.0017$; *** $p \leq 0.00017$. In the TT condition, the paired test compares, within the same subjects, the models retrained on the constrained signal with the baseline models.

| | Full | $\alpha + \beta$ isolation (TO) | | | $\alpha + \beta$ ablation (TO) | | | $\alpha + \beta$ isolation (TT) | | |
|---|---|---|---|---|---|---|---|---|---|---|
| Model | spectrum | Acc. | ΔAcc | Sig. | Acc. | ΔAcc | Sig. | Acc. | ΔAcc | Sig. |
| **Cho2017 ($N = 13$)** | | | | | | | | | | |
| CSP+LDA | 0.89 ± 0.11 | 0.57 ± 0.16 | −0.32 | ** | 0.84 ± 0.16 | −0.04 | ns | 0.66 ± 0.18 | −0.23 | * |
| FBCSP | 0.88 ± 0.13 | 0.51 ± 0.05 | −0.36 | ** | 0.57 ± 0.13 | −0.31 | ** | 0.69 ± 0.16 | −0.19 | * |
| EEGNet | 0.89 ± 0.13 | 0.55 ± 0.13 | −0.34 | ** | 0.84 ± 0.17 | −0.04 | ns | 0.64 ± 0.17 | −0.25 | * |
| CTNet | 0.84 ± 0.16 | 0.54 ± 0.10 | −0.31 | ** | 0.83 ± 0.17 | −0.02 | ns | 0.60 ± 0.17 | −0.24 | * |
| ATCNet | 0.88 ± 0.15 | 0.57 ± 0.15 | −0.31 | * | 0.83 ± 0.19 | −0.04 | ns | 0.61 ± 0.18 | −0.27 | * |
| SincNet | 0.91 ± 0.13 | 0.57 ± 0.13 | −0.34 | ** | 0.86 ± 0.18 | −0.05 | ns | 0.65 ± 0.17 | −0.26 | ** |
| **Dreyer2023A ($N = 24$)** | | | | | | | | | | |
| CSP+LDA | 0.77 ± 0.10 | 0.71 ± 0.14 | −0.06 | ns | 0.61 ± 0.10 | −0.16 | *** | 0.74 ± 0.15 | −0.02 | ns |
| FBCSP | 0.78 ± 0.14 | 0.54 ± 0.09 | −0.23 | *** | 0.51 ± 0.05 | −0.26 | *** | 0.74 ± 0.16 | −0.04 | ns |
| EEGNet | 0.72 ± 0.13 | 0.56 ± 0.12 | −0.16 | *** | 0.67 ± 0.12 | −0.05 | ** | 0.70 ± 0.17 | −0.02 | ns |
| CTNet | 0.63 ± 0.12 | 0.53 ± 0.10 | −0.10 | *** | 0.61 ± 0.10 | −0.02 | * | 0.63 ± 0.17 | −0.01 | ns |
| ATCNet | 0.68 ± 0.14 | 0.58 ± 0.12 | −0.10 | *** | 0.63 ± 0.11 | −0.05 | * | 0.66 ± 0.17 | −0.02 | ns |
| SincNet | 0.80 ± 0.13 | 0.65 ± 0.16 | −0.15 | *** | 0.64 ± 0.13 | −0.16 | *** | 0.71 ± 0.17 | −0.09 | ** |
| **Lee2019s1 ($N = 4$)** | | | | | | | | | | |
| CSP+LDA | 0.86 ± 0.06 | 0.83 ± 0.10 | −0.04 | ns | 0.54 ± 0.06 | −0.33 | ns | 0.93 ± 0.07 | +0.06 | ns |
| FBCSP | 0.94 ± 0.05 | 0.55 ± 0.07 | −0.39 | ns | 0.61 ± 0.19 | −0.32 | ns | 0.91 ± 0.09 | −0.02 | ns |
| EEGNet | 0.79 ± 0.16 | 0.61 ± 0.18 | −0.18 | ns | 0.64 ± 0.14 | −0.16 | ns | 0.80 ± 0.16 | +0.00 | ns |
| CTNet | 0.54 ± 0.04 | 0.52 ± 0.02 | −0.02 | ns | 0.52 ± 0.05 | −0.02 | ns | 0.66 ± 0.13 | +0.11 | ns |
| ATCNet | 0.60 ± 0.18 | 0.60 ± 0.18 | −0.01 | ns | 0.53 ± 0.08 | −0.07 | ns | 0.68 ± 0.23 | +0.08 | ns |
| SincNet | 0.83 ± 0.13 | 0.76 ± 0.17 | −0.07 | ns | 0.61 ± 0.09 | −0.22 | ns | 0.85 ± 0.10 | +0.02 | ns |
| **Lee2019s2 ($N = 9$)** | | | | | | | | | | |
| CSP+LDA | 0.91 ± 0.05 | 0.74 ± 0.22 | −0.16 | ns | 0.68 ± 0.18 | −0.22 | ns | 0.80 ± 0.24 | −0.11 | ns |
| FBCSP | 0.87 ± 0.12 | 0.62 ± 0.24 | −0.25 | * | 0.53 ± 0.08 | −0.34 | * | 0.81 ± 0.19 | −0.06 | ns |
| EEGNet | 0.73 ± 0.14 | 0.60 ± 0.15 | −0.13 | ns | 0.68 ± 0.15 | −0.05 | ns | 0.76 ± 0.18 | +0.03 | ns |
| CTNet | 0.63 ± 0.14 | 0.53 ± 0.09 | −0.10 | ns | 0.61 ± 0.14 | −0.02 | * | 0.66 ± 0.17 | +0.04 | ns |
| ATCNet | 0.67 ± 0.17 | 0.55 ± 0.14 | −0.12 | ns | 0.64 ± 0.17 | −0.02 | ns | 0.71 ± 0.19 | +0.04 | ns |
| SincNet | 0.83 ± 0.19 | 0.65 ± 0.21 | −0.18 | * | 0.69 ± 0.18 | −0.14 | * | 0.74 ± 0.21 | −0.09 | ns |

**Table S4:** Numerical summary of spatial manipulation experiments for the Top-performing cohort. Mean classification accuracy ($\pm$ SD) and $\Delta$Acc are reported for the six decoding architectures and four dataset cohort (Cho2017: $N = 13$; Dreyer2023A: $N = 24$; Lee2019s1: $N = 4$; Lee2019s2: $N = 9$). Numbers of trainable parameters of the models trained on the baseline montage (27, 21 and 20 channels for Cho2017, Dreyer2023A and Lee2019, respectively), which are the models used in the TO experiments, are given in Table S2. Models trained during TT receive only the five SM electrodes as input and therefore have fewer parameters (e.g., 25 for CSP+LDA and 121 for FBCSP across all datasets). Performance columns compare the baseline montage against three spatial manipulations: TO SM isolation (models trained on the baseline montage and tested with only the five sensorimotor electrodes C3, C1, Cz, C2, C4 retained), TO SM ablation (models trained on the baseline montage and tested with those five electrodes set to zero), and TT SM isolation (models retrained and tested exclusively on the five SM electrodes). $\Delta$Acc denotes the mean accuracy of the manipulated condition minus the baseline montage; negative values indicate a performance drop. Significance of a paired permutation test against the baseline montage with Bonferroni correction for six comparisons is reported in the Sig. columns: ns $p > 0.0083$; * $0.0017 < p \leq 0.0083$; ** $0.00017 < p \leq 0.0017$; *** $p \leq 0.00017$. In the TT condition, the paired test compares, within the same subjects, the models retrained on the constrained signal with the baseline models.

| | Baseline | SM isolation (TO) | | | SM ablation (TO) | | | SM isolation (TT) | | |
|---|---|---|---|---|---|---|---|---|---|---|
| Model | montage | Acc. | $\Delta$Acc | Sig. | Acc. | $\Delta$Acc | Sig. | Acc. | $\Delta$Acc | Sig. |
| **Cho2017 ($N = 13$)** | | | | | | | | | | |
| CSP+LDA | $0.89 \pm 0.11$ | $0.52 \pm 0.08$ | $-0.36$ | ** | $0.72 \pm 0.21$ | $-0.16$ | ** | $0.73 \pm 0.13$ | $-0.15$ | ** |
| FBCSP | $0.88 \pm 0.13$ | $0.55 \pm 0.10$ | $-0.32$ | ** | $0.79 \pm 0.18$ | $-0.08$ | ns | $0.79 \pm 0.14$ | $-0.09$ | ** |
| EEGNet | $0.89 \pm 0.13$ | $0.64 \pm 0.20$ | $-0.25$ | ** | $0.80 \pm 0.18$ | $-0.08$ | ns | $0.83 \pm 0.17$ | $-0.06$ | ** |
| CTNet | $0.84 \pm 0.16$ | $0.60 \pm 0.12$ | $-0.25$ | ** | $0.82 \pm 0.18$ | $-0.02$ | ns | $0.84 \pm 0.17$ | $-0.01$ | ns |
| ATCNet | $0.88 \pm 0.15$ | $0.65 \pm 0.13$ | $-0.22$ | ** | $0.84 \pm 0.18$ | $-0.04$ | ns | $0.85 \pm 0.18$ | $-0.03$ | ns |
| SincNet | $0.91 \pm 0.13$ | $0.58 \pm 0.14$ | $-0.33$ | ** | $0.86 \pm 0.15$ | $-0.05$ | ns | $0.88 \pm 0.13$ | $-0.03$ | ns |
| **Dreyer2023A ($N = 24$)** | | | | | | | | | | |
| CSP+LDA | $0.77 \pm 0.10$ | $0.53 \pm 0.09$ | $-0.23$ | *** | $0.56 \pm 0.09$ | $-0.21$ | *** | $0.66 \pm 0.13$ | $-0.11$ | *** |
| FBCSP | $0.78 \pm 0.14$ | $0.57 \pm 0.10$ | $-0.20$ | *** | $0.59 \pm 0.08$ | $-0.18$ | *** | $0.79 \pm 0.13$ | $+0.01$ | ns |
| EEGNet | $0.72 \pm 0.13$ | $0.56 \pm 0.08$ | $-0.16$ | *** | $0.65 \pm 0.13$ | $-0.07$ | *** | $0.73 \pm 0.14$ | $+0.01$ | ns |
| CTNet | $0.63 \pm 0.12$ | $0.55 \pm 0.05$ | $-0.09$ | *** | $0.61 \pm 0.10$ | $-0.03$ | ns | $0.65 \pm 0.12$ | $+0.02$ | ns |
| ATCNet | $0.68 \pm 0.14$ | $0.57 \pm 0.06$ | $-0.12$ | *** | $0.65 \pm 0.11$ | $-0.04$ | ns | $0.67 \pm 0.14$ | $-0.02$ | ns |
| SincNet | $0.80 \pm 0.13$ | $0.60 \pm 0.09$ | $-0.20$ | *** | $0.69 \pm 0.12$ | $-0.11$ | *** | $0.77 \pm 0.15$ | $-0.03$ | * |
| **Lee2019s1 ($N = 4$)** | | | | | | | | | | |
| CSP+LDA | $0.86 \pm 0.06$ | $0.50 \pm 0.00$ | $-0.36$ | ns | $0.54 \pm 0.05$ | $-0.33$ | ns | $0.80 \pm 0.15$ | $-0.06$ | ns |
| FBCSP | $0.94 \pm 0.05$ | $0.70 \pm 0.24$ | $-0.24$ | ns | $0.58 \pm 0.07$ | $-0.36$ | ns | $0.98 \pm 0.03$ | $+0.04$ | ns |
| EEGNet | $0.79 \pm 0.16$ | $0.64 \pm 0.18$ | $-0.15$ | ns | $0.54 \pm 0.09$ | $-0.25$ | ns | $0.76 \pm 0.22$ | $-0.03$ | ns |
| CTNet | $0.54 \pm 0.04$ | $0.50 \pm 0.03$ | $-0.04$ | ns | $0.53 \pm 0.03$ | $-0.01$ | ns | $0.66 \pm 0.20$ | $+0.12$ | ns |
| ATCNet | $0.60 \pm 0.18$ | $0.55 \pm 0.10$ | $-0.05$ | ns | $0.55 \pm 0.09$ | $-0.05$ | ns | $0.70 \pm 0.24$ | $+0.10$ | ns |
| SincNet | $0.83 \pm 0.13$ | $0.67 \pm 0.17$ | $-0.16$ | ns | $0.59 \pm 0.09$ | $-0.24$ | ns | $0.91 \pm 0.07$ | $+0.08$ | ns |
| **Lee2019s2 ($N = 9$)** | | | | | | | | | | |
| CSP+LDA | $0.91 \pm 0.05$ | $0.50 \pm 0.00$ | $-0.41$ | * | $0.56 \pm 0.14$ | $-0.34$ | * | $0.78 \pm 0.10$ | $-0.12$ | * |
| FBCSP | $0.87 \pm 0.12$ | $0.64 \pm 0.16$ | $-0.23$ | * | $0.58 \pm 0.12$ | $-0.29$ | * | $0.87 \pm 0.09$ | $-0.01$ | ns |
| EEGNet | $0.73 \pm 0.14$ | $0.57 \pm 0.12$ | $-0.17$ | ns | $0.62 \pm 0.13$ | $-0.11$ | * | $0.75 \pm 0.17$ | $+0.02$ | ns |
| CTNet | $0.63 \pm 0.14$ | $0.53 \pm 0.03$ | $-0.10$ | ns | $0.60 \pm 0.13$ | $-0.03$ | ns | $0.65 \pm 0.16$ | $+0.03$ | ns |
| ATCNet | $0.67 \pm 0.17$ | $0.57 \pm 0.09$ | $-0.10$ | ns | $0.63 \pm 0.16$ | $-0.04$ | * | $0.68 \pm 0.19$ | $+0.01$ | ns |
| SincNet | $0.83 \pm 0.19$ | $0.61 \pm 0.16$ | $-0.22$ | * | $0.75 \pm 0.19$ | $-0.08$ | ns | $0.85 \pm 0.16$ | $+0.02$ | ns |

**Table S5:** Pooled linear mixed-effects model (LMM) estimates for experimental protocol characteristics. Fixed-effect regression coefficients ($\beta$), standard errors (SE), and $p$-values evaluating the influence of protocol regime (dynamic feedback vs. static/no feedback) and cue type (arrow vs. word indicators) on accuracy change ($\Delta$Acc). Analyses were conducted on the Top-performing cohort across three experimental conditions: Ablated (TO), Isolated (TO), and Isolated (TT). Random intercepts account for repeated measurements across decoder architectures per subject, pooled across all datasets ($N = 50$ subjects: 13 Cho2017, 24 Dreyer2023A, 4 Lee2019s1, 9 Lee2019s2).

| Condition | Fixed effect | $\beta$ (SE) | $p$ |
| --- | --- | --- | --- |
| Ablated (TO) | Feedback (dynamic vs. static/none) | 0.035 (0.028) | 0.216 |
| | Cue (arrows vs. words) | $-0.067$ (0.032) | 0.037 |
| Isolated (TO) | Feedback (dynamic vs. static/none) | 0.011 (0.045) | 0.808 |
| | Cue (arrows vs. words) | 0.183 (0.052) | $< 0.001$ |
| Isolated (TT) | Feedback (dynamic vs. static/none) | $-0.028$ (0.054) | 0.600 |
| | Cue (arrows vs. words) | 0.234 (0.061) | $< 0.001$ |

### S5 Influence of Experimental Protocol Characteristics

Beyond the spectral and spatial manipulations described above, we also examined whether broader experimental protocol characteristics, such as the presence and type of feedback (dynamic visual feedback vs. static/no feedback) and cue modality (arrow vs. word cues), relate to the observed model spectral sensitivity. Subjects across all four datasets/sessions were pooled together into a single linear mixed-effects model to evaluate protocol-level effects (Cho2017: no feedback, word cues; Lee2019: no feedback, arrow cues; Dreyer2023A: dynamic feedback, arrow cues) on $\Delta$Acc, with a random intercept accounting for nested subject variance across the six decoder architectures. Two dataset-level notes apply: first, although Lee2019s1 was excluded from the main spectral and spatial analyses due to the small subcohort size ($N = 4$), these four subjects were included here to maximize statistical power at the dataset level; second, the first two runs of Dreyer2023A were conducted without feedback and were used for model calibration, so the dataset is classified as “dynamic feedback” based on the four feedback runs that constitute the majority of its trials.

$$\Delta\text{Acc}_{\text{condition}} = \beta_0 + \beta_{\text{feedback}} \cdot \mathbb{I}(\text{feedback}) + \beta_{\text{cue}} \cdot \mathbb{I}(\text{cue}) + \sum_k \beta_k \cdot \mathbb{I}(\text{model} = k) + u_{\text{subject}} + \varepsilon$$

Because the three protocol configurations map one-to-one onto dataset identity, these estimates capture dataset-level variance rather than isolated causal effects. Table S5 details the fixed-effect estimates across three spectral conditions:

- *Cue modality (arrows vs. words).* Arrow cues were associated with higher accuracy under spectral isolation, both at test time only (TO; $\beta = 0.183$, $p < 0.001$) and during training and testing (TT; $\beta = 0.234$, $p < 0.001$). Under ablation the association was in the opposite direction ($\beta = -0.067$, $p = 0.037$).

- *Feedback regime (dynamic vs. none).* No significant effect in any condition (Ablated, $\beta = 0.035$, $p = 0.216$; Isolated TO, $\beta = 0.011$, $p = 0.808$; Isolated TT, $\beta = -0.028$, $p = 0.600$).

While these associations reflect macro-level paradigm differences rather than decoupled causal drivers, they provide a concrete record of how experimental design choices co-vary with model resilience across standardized benchmarks.
